# How the ground truth is defined decides the verdict on a cell-perturbation foundation model

**DOI:** 10.64898/2026.12.04.771352

**Authors:** Yaoyao Dong, Mengyao Yin, Mingzheng Li, Zihan Zhao, Jiahui Zhou, Bin Zheng, C. Yan Cheng, Congying Xie, Linxi Li

## Abstract

Ranked predictions from cell-perturbation foundation models are scored against a thresholded gene list, and the threshold is rarely reported with the result. We audited CellGemma, an open model released in December 2026, in reproductive toxicology, a domain outside its training distribution. Nineteen local inferences covered two ground-truth systems, a mouse Sertoli-specific *Invs* knockout and an in vivo PFAS exposure study, with three unrelated genes as negative controls. The same predictions were scored against three defensible definitions of that signature. With three replicates per negative control, nine control runs in total, the matched perturbation fell below the control mean under every definition (by 0.053, 0.094 and 0.049) but no difference reached significance (z = −0.38, −1.45 and −1.39). Under the pre-specified definition only 13–27 predicted genes are evaluable and every interval spans 0.5; the same input scored 0.312, 0.743 and 0.528 across three seeds, so the threshold, not the model, dominates the result. The direction is constant, the magnitude is not, and the worst-scoring run changes with the definition. The mechanism is an input echo: in the genetic arm 68–87% of predicted down-regulated genes were already among the input’s top-expressed genes, against a chance level of 5.5%; the output decomposes into 42% shared baseline, 31% input-specific and 27% non-reproducible signal. A single number quoted from this design is a statement about a threshold as much as about the model, so we propose that the threshold, the evaluable gene count and at least three negative controls be reported with it.

## 1. Introduction

Foundation models for cellular perturbation have moved quickly from proof of concept to proposed instruments of preclinical discovery. The proposition is attractive: given a basal expression profile and a description of an intervention, a model returns a ranked list of genes expected to move, and can therefore be used to triage compounds, prioritise targets, or design combinatorial experiments before any bench work is committed [1,2]. Several architectures now compete on this task, including variational models trained on paired perturbation profiles [1], compositional models that extrapolate to unseen drug combinations [2], and decoder-only transformers pre-trained on large transcriptomic corpora [3–5]. CellGemma, released in December 2026 under a permissive licence, is a recent implementation of the last approach. It couples a decoder-only language model, whose vocabulary has been extended with one token per human protein-coding gene, to a lightweight decoder that converts a ranked residual gene list into continuous expression estimates, and it is small enough to run on a single workstation graphics card [6].

The evidence offered for such models is almost entirely internal. Performance is reported on held-out partitions of the same perturbation datasets used for fine-tuning, which comprise small-molecule screens in cancer cell lines, CRISPR screens across several lines, cytokine-stimulated peripheral blood mononuclear cells, and clinical tumour cohorts [7–10]. The partition itself has not been released, so an independent party cannot reproduce the split, let alone audit it. A parallel difficulty has emerged in single-cell statistics more generally: differential expression conducted at the level of individual cells inflates false positives [12], pseudobulk aggregation performs better when the unit of inference is the donor [13], and integration benchmarks show that a method’s apparent advantage can disappear under a different evaluation design [14]. For perturbation prediction specifically, a systematic comparison has found that deep-learning models do not yet outperform simple linear baselines on held-out perturbations [11]. What these analyses have in common is a missing denominator: the performance of an input that cannot possibly be informative.

Reproductive toxicology is an informative place to test these claims, for a structural rather than a topical reason. None of the model’s fourteen dataset-specific decoders is trained on gonadal tissue, and the perfluoroalkyl substances we use as chemical probes are absent from its fine-tuning corpus. Sertoli cells, which nurse developing germ cells through spermatogenesis, are a standard target of male reproductive toxicology [15], and perfluoroalkyl substances are among the most widely studied emerging contaminants acting on this system [16,17]. The domain is therefore out of distribution by construction, and any signal it yields cannot be attributed to memorisation of the ground truth. It is also a domain that needs credible in silico alternatives, because male reproductive endpoints are expensive to measure, poorly represented in regulatory toxicology, and increasingly constrained by animal-welfare requirements.

We report a controlled audit built around three questions. First, does the matched perturbation outperform negative controls when both are scored against a real knockout signature? Second, if it does not, is the failure random, or is the model systematically reporting something else? Third, is either answer an artefact of the numerical compromises needed to fit a 7.7-billion-parameter model onto an 11 GB card? Our contributions are four: a design with three negative controls, technical replicates and a no-quantisation replication, all fixed before analysis with the one endpoint amendment disclosed in Section 2.4; the demonstration that one set of predictions yields three different verdicts under three defensible truth definitions, and that the input which appears worst changes with them; a quantitative decomposition of the model’s output into shared, input-specific and non-reproducible components; and a minimum reporting checklist that any laboratory can apply to any model of this class at negligible cost.

## 2. Materials and methods

### 2.1 Model and inference configuration

We used google/cellgemma-e4b (released 1 December 2026; Apache 2.0), built on Gemma 4 E4B: 42 layers, a 16 K context window, and a vocabulary of 282,240 tokens including one token per human protein-coding gene. The distributed checkpoint contains 7,730,531,370 parameters, all in bfloat16, of which 3.04 B sit in the per-layer embedding table that is consulted only at lookup rather than on every forward pass; the vendor accordingly designates the model 8 B total with 4.5 B effective. We refer to it as a 7.7 B-parameter model because that is what the released files contain.

The official prompt template was reproduced verbatim: a fixed preamble, the perturbation description, Source: (the top 1,000 expressed genes of the control cell, in descending order), Mean Global prediction: (the top 1,000 genes of the dataset mean-shift baseline), and Target:. Prompts were wrapped as <bos> <|turn>user\n…<turn|>\n<|turn>model\n and tokenised with add_special_tokens=False to avoid duplicating the beginning-of-sequence token. Sampling used do_sample=True and temperature = 0.7. Genetic perturbations were described by the target gene’s knowledge-graph sentence supplied with the model, never by the bare symbol; small molecules were described by name, SMILES and concentration with explicit units. The assembled prompt occupied 4,444–4,499 tokens in the K562 context and 4,137–4,157 in the Tahoe context, leaving the 8,192-token generation budget inside the 16 K context window.

Inference ran on a single NVIDIA RTX 2080 Ti with 11 GB of memory, under Python 3.12, PyTorch 2.7.1 with CUDA 12.6, transformers 5.25.0 and bitsandbytes 0.50.2. Because the per-layer embedding table alone requires 6.1 GB in bfloat16 and cannot be quantised, the model was loaded in 4-bit NF4 with double quantisation, that table pinned to host memory, and the 42 transformer blocks on the device; this required an explicit device map and the llm_int8_enable_fp32_cpu_offload option, since automatic dispatch rejects CPU-resident modules under 4-bit.

Scaling dot-product attention was used throughout, as flash-attention kernels are unavailable on this compute capability. Loading took 127–163 s; peak device memory during generation was 9.16 GB. Decode throughput was 0.79–0.85 tokens s⁻¹, limited by the host-to-device synchronisation introduced by the offloaded embedding table rather than by arithmetic throughput; utilisation of the device remained near 50%. We note in passing that a float16 compute dtype, which would otherwise be preferable on this hardware, produced a device-side assertion failure in the sampling path, so bfloat16 was used for all runs.

### 2.2 Ground truth 1: *Invs* conditional knockout

Inversin, the product of *INVS*, acts as a molecular switch between canonical and non-canonical Wnt signalling [18]. Sertoli cell-specific *Invs* knockout testes were compared with wild-type littermates, n = 3 versus 3, with an additional three Amh-Cre-only animals available as a Cre control against which the Cre effect could in principle be subtracted. Total RNA was sequenced and quantified against GRCm38 with the fastp, HISAT2 and StringTie pipeline, expression was expressed as RSEM FPKM, and differential expression was tested with DESeq2. The frozen significance criterion was Benjamini–Hochberg FDR < 0.05 [20] with |fold change| ≥ 2, giving 1,921 genes (559 up-regulated, 1,362 down-regulated). A permissive criterion of q < 0.05 alone gave 5,359 genes and was carried through the entire analysis as a sensitivity check; no conclusion in this paper depends on which criterion is used. The animals were adult males.

### 2.3 Ground truth 2: in vivo PFAS exposure

GSE262137 profiled whole mouse testis after vehicle, PFOS (5 or 20 mg kg⁻¹) or the PFAS replacement GenX (HFPO-DA, 20 mg kg⁻¹), n = 3 per group, and was analysed with limma on log-CPM values. GenX 20 mg kg⁻¹ versus vehicle yielded 5,833 genes at FDR < 0.05. PFOS 20 mg kg⁻¹ yielded 14 genes at the same threshold, too few to support a per-compound evaluation, and PFOS was therefore retained only as a chemical-family contrast rather than as a truth set. Because this dataset is whole testis rather than a purified cell type, its differential expression conflates changes within cells with changes in cell composition; we return to this in Section 4.5.

### 2.4 Perturbation set and analysis plan

This study was not registered, and we therefore describe it as exploratory. Where we write that a choice was fixed before analysis, we mean only that it was recorded before the corresponding outputs were inspected; every subsequent change is reported in this section. Nine inputs were fixed before any model output was inspected: MYC, INVS and the three negative controls described below in the genetic arm, and GenX, PFOS, PFOA and PFHxS in the chemical arm. Two deviations from that list are recorded here. PFHxS was not run and is not analysed. WY-14643 and fenofibrate were added to the chemical arm as PPARα agonists, chosen as positive controls because their pharmacology is well characterised, which brings the executed panel to ten inputs. MYC served as an in-distribution sanity check, as it is present in the model’s fine-tuning data; it is reported separately and excluded from every performance claim, because a model reproducing a perturbation it was trained on tells us about the pipeline rather than about generalisation.

One amendment to the analysis plan was made after the first pilot run and is recorded here for transparency. The original primary endpoint was the absolute AUC against the ground truth, with a pre-specified band of 0.55–0.65 considered “partial transfer”. The pilot showed that an irrelevant gene fell inside that band, and the endpoint was therefore changed to the difference between the matched perturbation and the mean of the negative controls (ΔAUC), with the negative-control distribution serving as the empirical null. The amendment was made before any between-input comparison was computed and does not alter the direction of any hypothesis. The complete design, comprising the two ground truths, the model readout and the three control layers, is summarised in Fig. 1a.

**Fig. 1.**
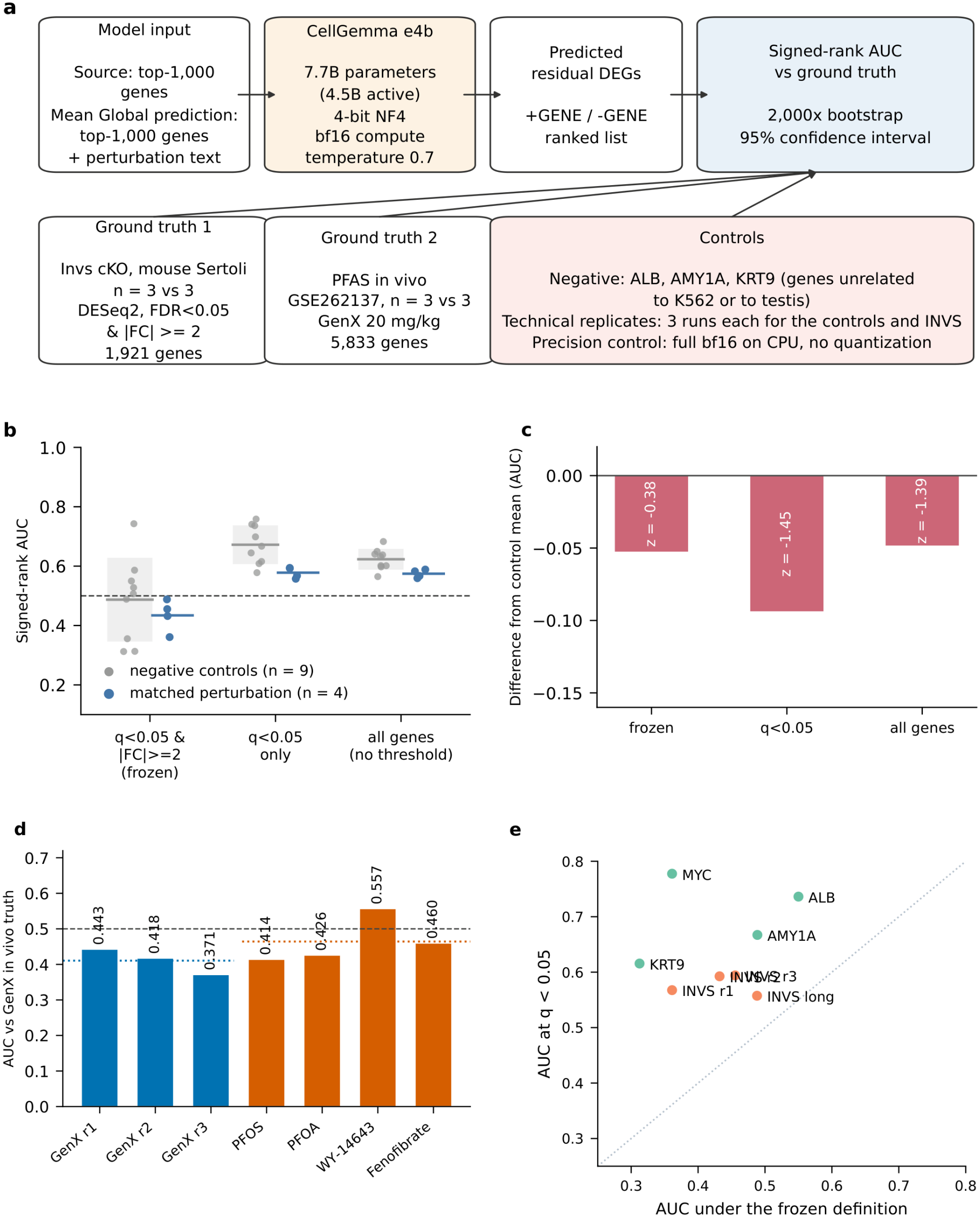
Design and the dependence of the verdict on the truth definition. (a) Two ground-truth systems outside the model’s training distribution, the model input and readout, and the three control layers. (b) The same eight genetic-arm predictions scored against three definitions of one knockout signature: 1,921 genes at FDR < 0.05 with a two-fold change, all 5,358 genes at q < 0.05, and every gene carrying a signed fold change. Grey points are the nine negative-control runs, blue the four INVS runs; bars are means and the band is one standard deviation of the control distribution. (c) Difference between the matched-perturbation mean and the control mean under each definition, with the corresponding z statistic. (d) Signed-rank AUC of every compound prediction against the in vivo GenX signature; dotted lines mark the two group means. (e) The same genetic-arm runs plotted under the frozen and the q < 0.05 definitions; the dotted diagonal is equality, so vertical distance is the shift induced by the threshold alone.

### 2.5 Negative controls

Three genes unrelated both to the K562 erythroleukaemia context and to testis were used as genetic negative controls: ALB (liver-specific), AMY1A (salivary amylase) and KRT9 (skin keratin). All three are absent from the K562 expression profile and are not expected to produce a testis-relevant response if the model generalises. For the chemical arm the analogous control is cross-compound: every compound’s prediction was scored against every other compound’s ground truth, so the matched compound could be compared with mismatched compounds processed through an identical pipeline. This design has the advantage that the controls are not artificial: they are real perturbagens whose only defect is that they do not match the truth.

### 2.6 Technical replicates

INVS, WY-14643 and GenX were each run three times with different random seeds; all other inputs were run once. Replicate agreement is reported as pairwise Jaccard indices between the down-regulated gene sets, and it supplies the denominator without which no between-input comparison is interpretable: if two runs of the same input disagree as much as two runs of different inputs, then the model is not encoding input identity at all, and any apparent specificity is noise. In the cross-compound comparison of Section 3.6 the three GenX replicates constitute the matched group, and one run per mismatched compound enters the comparison, the two additional WY-14643 replicates being used only for the within-input estimate.

### 2.7 Metrics

#### Signed-rank AUC

Predicted up-regulated genes were scored by descending rank within the up list, and down-regulated genes by ascending negative rank within the down list; the ground-truth label was the sign of log2 fold change, restricted to genes significant at the chosen criterion. Confidence intervals came from 2,000 bootstrap resamples of the ground-truth genes, and were computed separately for each run.

#### Input echo

The fraction of the predicted down-regulated set that is already present in the Source: top 1,000 of the input cell. The chance level is 1,000 divided by the decoder vocabulary size: 0.0548 for the K562 context (18,238 genes) and 0.0507 for the Tahoe context (19,720 genes).

#### Programme Jaccard

|A ∩ B| / |A ∪ B| between two predicted gene sets. The random baseline was obtained by drawing equal-sized sets from the decoder vocabulary 300 times, giving 0.0072 ± 0.0036 for the K562 context and 0.0069 ± 0.0037 for the Tahoe context.

#### Output decomposition

For two sets of equal size n and Jaccard index J, the intersection size is |A ∩ B| = J·2n/(1+J). The within-input Jaccard therefore gives the reproducible ceiling of the prediction, the between-input Jaccard gives the component shared by different inputs, and the difference between them is the input-specific component. The remainder, one minus the within-input fraction, is not reproducible and represents run-to-run variation.

A note on gene identity. Predicted symbols are human HGNC names and both ground truths are murine, so matching was done by identical symbol after upper-casing, with no ortholog conversion; a prediction that has no mouse counterpart under that rule is simply not scored. Across the genetic arm 29-35% of the unique predicted symbols intersect the differentially expressed truth set. To test whether this shortcut drives the results we repeated every value restricted to symbols that occur exactly once in the truth table, which removes any one-to-many ambiguity: the largest change was 0.001 in AUC. Duplicate symbols within a prediction were also left in place in the primary analysis and removed in a sensitivity check; the genetic arm contains 75 duplicated tokens in total, 1-12 per run, and deduplication moves no AUC by more than 0.01.

### 2.8 Controls for numerical artefacts

Two artefacts could generate an echo without any model behaviour, and each was addressed directly. To exclude quantisation, INVS and ALB were re-run in full bfloat16 on the CPU with no quantisation at all, at 0.51–0.55 tokens s⁻¹, which made the control affordable in practice. To exclude truncation, INVS was re-run with max_new_tokens = 8192; the model terminated itself at 2,289 tokens, and that single output was analysed at 512, 1,024 and 2,289 tokens so that the effect of length could be read directly from one generation rather than confounded with run-to-run variation.

One statistical caveat applies throughout. The number of genes parsed from a fixed token budget differs slightly between precisions: 512 tokens yielded 256 up and 256 down in 4-bit but 128 and 128 in bfloat16. Cross-precision comparisons are therefore restricted to echo ratios and programme composition, which are internal ratios of each list, and are never made on AUC, which depends on the composition of the set being scored.

### 2.9 Code, data and computation

All inference ran locally on the workstation described above; no data were transmitted to any external service, and no cloud compute was used. Raw generations, parsed gene lists, derived tables, plotting code and the vector figure panels are deposited at Zenodo under DOI 10.5281/zenodo.24768865 (version 1.3: 10.5281/zenodo.24829152), and every number reported here can be recomputed from that deposit by running analyze_all.py and chemical_arm_auc.py.

## 3. Results

### 3.1 The verdict depends on how the ground truth is defined

The same eight predictions were scored against three definitions of the same knockout signature: the pre-specified set of 1,921 genes at FDR < 0.05 and at least a two-fold change, all 5,358 genes at q < 0.05, and every gene carrying a signed fold change with no threshold at all (Table 1). With three replicates for each negative control, nine control runs in total, the matched perturbation fell below the control mean under all three definitions, by 0.053, 0.094 and 0.049 respectively, so the direction of the effect is stable. Almost nothing else is. None of the three differences reaches conventional significance (z = −0.38, −1.45 and −1.39).

**Table 1.** Genetic arm: all runs against the frozen 1,921-gene knockout signature. The frozen criterion is BH FDR < 0.05 with |fold change| >= 2. Only predictions that intersect this set can be scored, and that intersection is small.

| **Run** | **Input** | **Tokens** | **Genes (up/down)** | **Echo (down)** | **Evaluable genes** | **AUC (primary)** | **95% CI** | **AUC (q<0.05)** | **AUC (all genes)** |
|---|---|---|---|---|---|---|---|---|---|
| MYC | in-distribution sanity check | 1,024 | 256/256 | 0.727 | 13 | 0.361 | 0.000-0.767 | 0.778 | 0.643 |
| ALB | negative control | 1,024 | 256/256 | 0.824 | 24 | 0.550 | 0.306-0.778 | 0.736 | 0.632 |
| AMY1A | negative control | 1,024 | 256/256 | 0.711 | 27 | 0.489 | 0.243-0.728 | 0.667 | 0.598 |
| KRT9 | negative control | 1,024 | 256/256 | 0.680 | 18 | 0.312 | 0.077-0.597 | 0.616 | 0.641 |
| INVS (run 1) | target | 512 | 256/256 | 0.754 | 25 | 0.361 | 0.128-0.632 | 0.568 | 0.560 |
| INVS (run 2) | target | 1,024 | 256/256 | 0.730 | 18 | 0.432 | 0.153-0.716 | 0.593 | 0.567 |
| INVS (run 3) | target | 1,024 | 256/256 | 0.699 | 22 | 0.455 | 0.167-0.781 | 0.594 | 0.583 |
| INVS (long) | target, 2,289 tokens | 2,289 | 653/488 | 0.629 | 19 | 0.488 | 0.193-0.783 | 0.557 | 0.589 |

The primary column uses the frozen truth set throughout. The two remaining columns repeat the same predictions against two other defensible definitions of the same ground truth: all genes at q < 0.05 (5,358 genes), and every gene in the table carrying the sign of its fold change with no threshold at all (34,016 genes). CIs are 2,000-resample percentile bootstrap intervals over the evaluable genes. The two bf16 runs are not scored here; including them would confound precision with generation budget (Section 2.8).

**Table 2.**
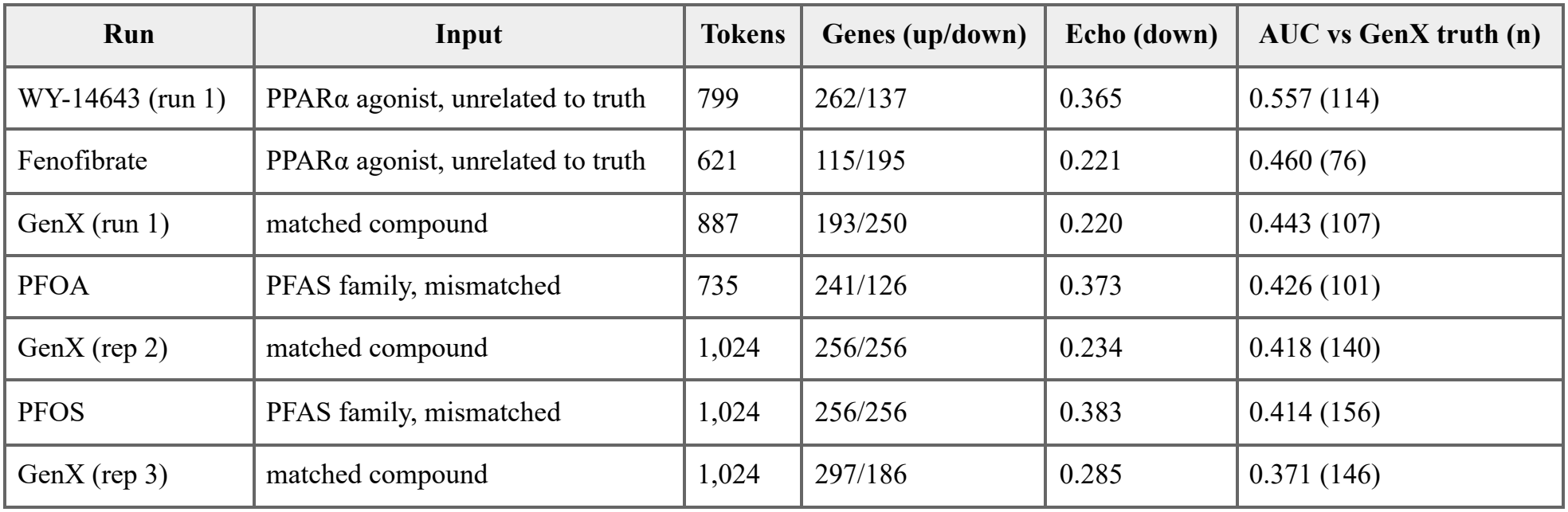
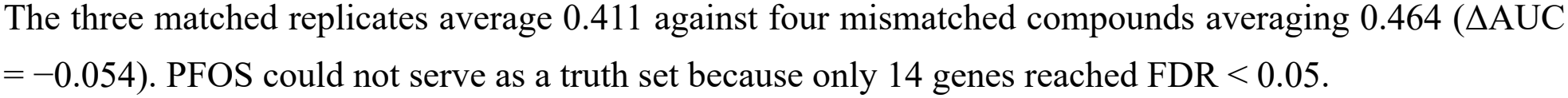
Chemical arm: the seven runs entering the cross-compound comparison.

| **Run** | **Input** | **Tokens** | **Genes (up/down)** | **Echo (down)** | **AUC vs GenX truth (n)** |
|---|---|---|---|---|---|
| WY-14643 (run 1) | PPARα agonist, unrelated to truth | 799 | 262/137 | 0.365 | 0.557 (114) |
| Fenofibrate | PPARα agonist, unrelated to truth | 621 | 115/195 | 0.221 | 0.460 (76) |
| GenX (run 1) | matched compound | 887 | 193/250 | 0.220 | 0.443 (107) |
| PFOA | PFAS family, mismatched | 735 | 241/126 | 0.373 | 0.426 (101) |
| GenX (rep 2) | matched compound | 1,024 | 256/256 | 0.234 | 0.418 (140) |
| PFOS | PFAS family, mismatched | 1,024 | 256/256 | 0.383 | 0.414 (156) |
| GenX (rep 3) | matched compound | 1,024 | 297/186 | 0.285 | 0.371 (146) |

The three matched replicates average 0.411 against four mismatched compounds averaging 0.464 (ΔAUC = −0.054). PFOS could not serve as a truth set because only 14 genes reached FDR < 0.05.

Under the pre-specified definition the analysis is uninformative rather than negative. Only 13–27 genes of each prediction intersect the truth set, so each AUC rests on a few dozen observations and its interval spans most of the unit range; all eight runs, including the three negative controls and the in-distribution sanity check, produced intervals containing 0.5. The matched perturbation reached **0.361** (95% CI 0.128–0.632, n = 25) against a control mean of 0.487 ± 0.141 (z = −0.38), and the lowest score in the panel belonged not to the target but to one of the KRT9 replicates, at 0.312.

That single number is the clearest evidence of how much the frozen definition depends on sampling rather than on the model. The same input, the same prompt and the same decode budget produced KRT9 scores of 0.312, 0.743 and 0.528 across three seeds, a spread of 0.43 on a scale where 0.5 means no information. Under the q < 0.05 definition the same three runs gave 0.616, 0.741 and 0.645, a spread of 0.13. A threshold that makes one input vary by more than four tenths of the AUC cannot support a between-input comparison at this sample size.

The reason is a property of the threshold, not of the model. The frozen criterion selects genes whose median rank in the K562 expression profile is 11,066 of 18,238, while the model draws its predictions almost entirely from the top of that profile; the two sets barely overlap, and the handful of genes that survive determine the score. Relaxing the fold-change cut to zero restores an overlap of 149–176 genes, and removing the significance cut as well restores 451–476. With the larger denominators the intervals tighten and the negative controls converge: their spread falls from 0.312–0.550 under the frozen definition to 0.598–0.641 without thresholds.

The ordering changes with them. Against all genes at q < 0.05 the matched perturbation is the lowest of the four, which is the result a specific model would produce and the one we originally set out to test (Fig. 1b and Fig. 1c) Prediction models of this kind are usually compared against linear or distance baselines before a biological reading is offered [21], and plotting the same runs under two definitions shows that the threshold alone shifts individual values by up to 0.19 without changing any prediction (Fig. 1e).; plotting the same runs under two definitions side by side shows that the threshold shifts individual values by up to 0.19 without changing any prediction (Fig. 1e); against every signed gene it is second lowest; under the pre-specified definition it is second lowest again but for the opposite reason, because the scores are noise. We therefore report all three and decline to nominate a winner among them. What the comparison establishes is that the choice of truth definition is not a technicality: it moves the effect estimate by a factor of nearly two, changes which run appears worst, and can convert a clear directional result into an uninformative one without any change to the model or its inputs.

### 3.2 The predicted down-regulated programme is a re-statement of the input

For every genetic run, the majority of predicted down-regulated genes were already among the top-expressed genes supplied in the prompt. The echo fraction was 0.824 for ALB, 0.754 for INVS, 0.727 for MYC, 0.711 for AMY1A and 0.680 for KRT9, against a chance level of 0.055, a 12- to 15-fold enrichment (Fig. 2a). The enrichment is not an artefact of the 1,000-gene cut-off: pooling the five runs, 81-90% of predicted down-regulated genes fell in the highest decile of the input expression ranking and fewer than 2% in any other decile (Fig. 2b). The rank distribution shows the same concentration more finely, with the cumulative curve running well above the uniform diagonal over the top third of the profile (Fig. 2c), and the echo is strongest where the prediction is longest (Fig. 2d). The enrichment survives any reasonable cut-off for the Source set, from 250 to 2,000 genes (Fig. 2e), and it is large in absolute terms as well as in proportion (Fig. 2f). The model is therefore not primarily predicting which genes a given perturbation will lower; it is largely reporting which genes the cell currently expresses, a quantity that was supplied to it in the prompt. Because highly expressed genes are over-represented among differentially expressed genes in real data, this single property is sufficient to make any input, including an irrelevant one, produce a list that correlates with almost any ground truth.

**Fig. 2.**
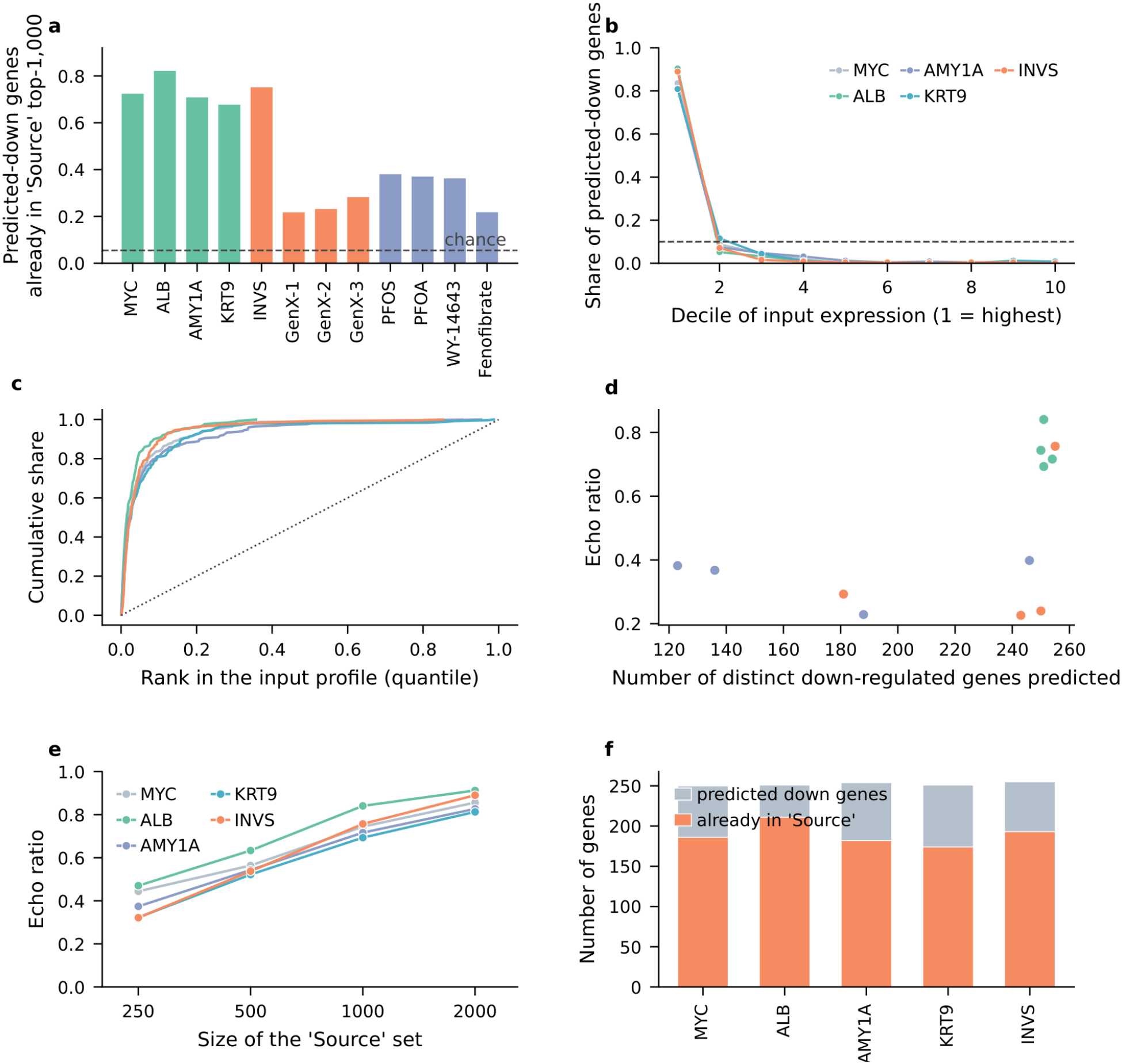
Input echo. (a) Proportion of predicted down-regulated genes already present in the Source: top 1,000, for every genetic run and every chemical compound, against the chance level of 5.5%. (b) Position of those genes within deciles of the input expression ranking. (c) Cumulative distribution of their ranks; the diagonal marks the uniform expectation. (d) Echo ratio against the number of distinct down-regulated genes predicted. (e) Echo ratio recomputed against Source sets of 250, 500, 1,000 and 2,000 genes, showing that the enrichment does not depend on the cut-off. (f) Absolute counts: how many genes each run predicts, and how many of those were already in the prompt.

The up-regulated list behaved differently and is reported separately for accuracy. Erythroid markers dominated the highest ranks (9 of the first 10 up-regulated genes in the long generation), but their share decayed steadily with rank: 70% of the top 20, 32% of the top 50, 9.5% of the top 200, and 3.2% of the full 653-gene list, which is indistinguishable from the 3.2% expected by chance under the vocabulary composition. The erythroid signal is thus a rank-position phenomenon consistent with the K562 erythroleukaemic lineage, not a description of the list as a whole, and the list tail contained no interpretable co-expression structure. We state this explicitly because an earlier internal reading of the same output described the up-regulated list as an erythroid programme, which the rank-resolved analysis does not support.

### 3.3 The model is reproducible and responds to its input

The echo does not mean the model ignores the perturbation. With three replicates per input, the within-input Jaccard of the down-regulated set was 0.577 (range 0.552–0.604) in the genetic arm and 0.556 (0.467–0.700) in the chemical arm, against between-input values of 0.269 (0.165–0.456) and 0.227 (0.129–0.290) respectively. The two distributions were completely separated in both arms, and both lay one to two orders of magnitude above the random baseline of 0.0072 ± 0.0036 (Fig. 3a; Table 3). Comparing all sixteen runs pairwise separates the two cell contexts into distinct blocks: the median Jaccard was 0.294 within the K562 block and 0.247 within the Tahoe block, against 0.002 between contexts (Fig. 3b). Each run is closest to its own replicates (Fig. 3d), and mean cross-input similarity is systematically higher in the genetic arm than in the chemical arm (Fig. 3c). Grouped by pair type the three regimes separate by more than an order of magnitude (Fig. 3e), and the same Jaccard can correspond to very different numbers of shared genes (Fig. 3f). The model therefore reproduces its own output for a given input at roughly twice the agreement it shows between different inputs, and different inputs do produce measurably different lists. The failure documented in Sections 3.1 and 3.2 is not a failure to respond; it is a failure to respond with the right biology.

**Fig. 3.**
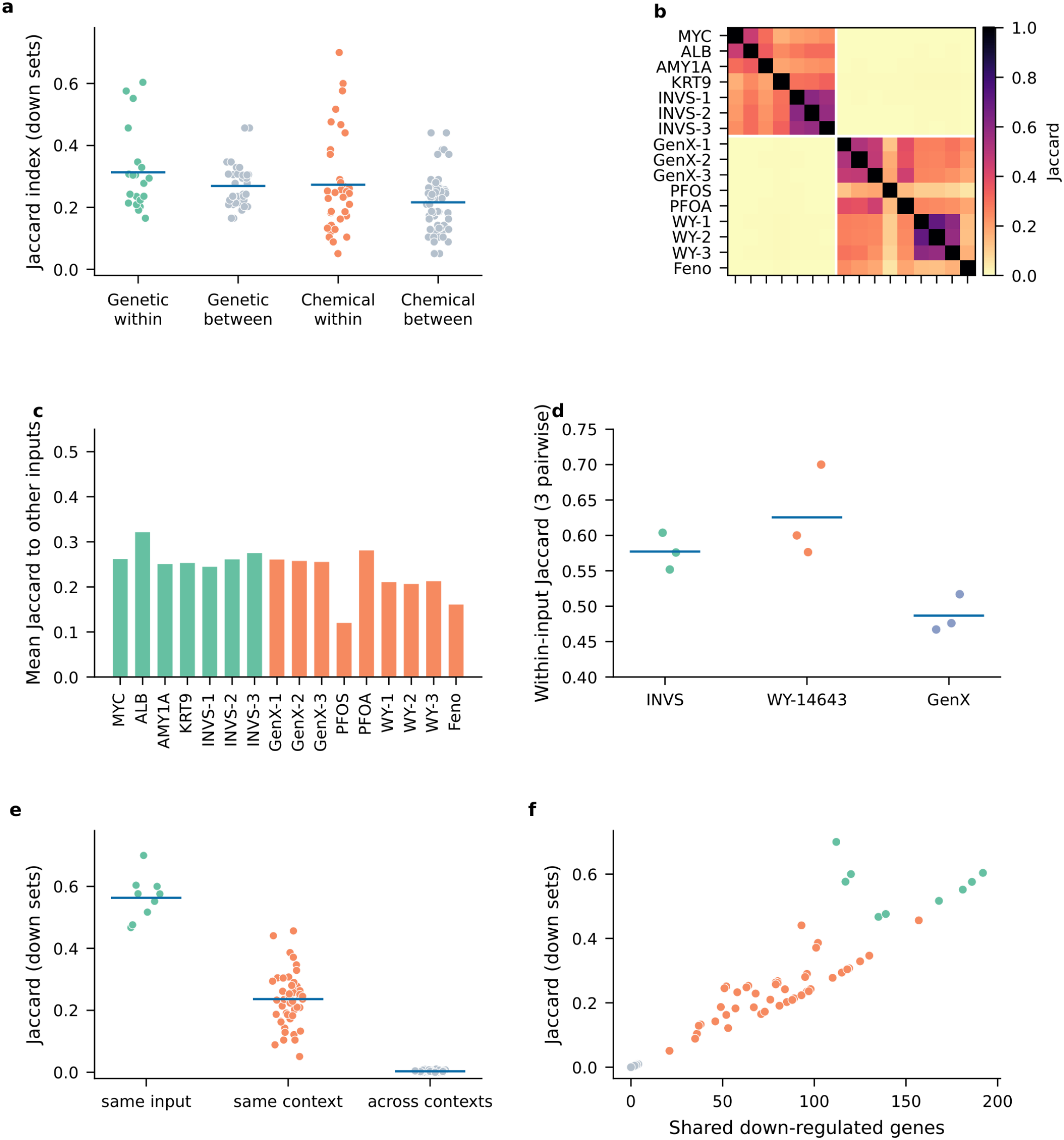
Reproducibility. (a) Within-input and between-input Jaccard indices of the predicted down-regulated sets for both arms; bars are group means. (b) Full pairwise Jaccard matrix for the sixteen runs, in which the two cell contexts form separate blocks. (c) Mean Jaccard of each run against all runs of other inputs in the same context. (d) Within-input Jaccard for the three replicated inputs. (e) The same pairwise values grouped into same-input, same-context and across-context pairs, which separate by more than an order of magnitude. (f) Shared genes against Jaccard for every pair; the relation is strongly non-linear, so identical Jaccard values can hide very different amounts of overlap.

**Table 3.**
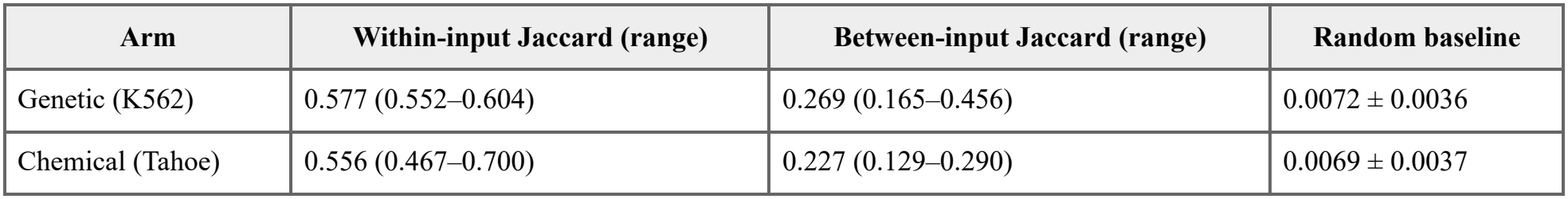
Within- versus between-input agreement.

**Table 4.** Ground truths and processing criteria.

| **Truth** | **Source** | **Design** | **Pipeline** | **Significance** | **Genes** |
|---|---|---|---|---|---|
| *Invs* cKO | this laboratory | Sertoli-specific knockout vs WT, 3 vs 3 (+3 Cre-only) | GRCm38, RSEM/FPKM, DESeq2 | BH FDR < 0.05 and \|FC\| ≥ 2 | 1,921 (559 up / 1,362 down) |
| GenX in vivo | GSE262137 | 20 mg kg<sup>−1</sup> vs vehicle, whole testis, 3 vs 3 | limma | FDR < 0.05 | 5,833 |
| PFOS in vivo | GSE262137 | 20 mg kg<sup>−1</sup> vs vehicle, whole testis, 3 vs 3 | limma | FDR < 0.05 | 14 (underpowered) |

### 3.4 Output decomposes into three components

Applying the set-overlap identity to the within- and between-input Jaccard values separates the output into three quantities: a component shared by all inputs, a component specific to the input, and run-to-run noise. For the genetic arm the split was **42.4% shared baseline, 30.8% input-specific and 26.8% not reproducible**; for the chemical arm it was 37.0%, 34.5% and 28.5% (Fig. 4a). Computed separately for the three inputs that had technical replicates, the input-specific share was 33.7% for INVS, 49.0% for WY-14643 and 25.5% for GenX, so the arm-level averages conceal a substantial spread between inputs (Fig. 4b). The three inputs separate cleanly in the within-versus-between plane (Fig. 4c), and their input-specific shares span 25.5% to 49.0% (Fig. 4d). Within a single input the replicate pairs themselves span a wide range, so the arm-level average conceals as much as it reveals (Fig. 4e), and the shared-gene counts behind those Jaccard values follow the exact relation rather than the linear approximation (Fig. 4f). The two arms are structurally almost identical despite differing in echo magnitude, up/down symmetry and perturbation class. Roughly four tenths of any prediction would be produced for any perturbation whatsoever, a further three tenths is run-to-run variation, and only about three tenths carries input identity, a quantity that, as Section 3.1 shows, need not correspond to the truth.

**Fig. 4.**
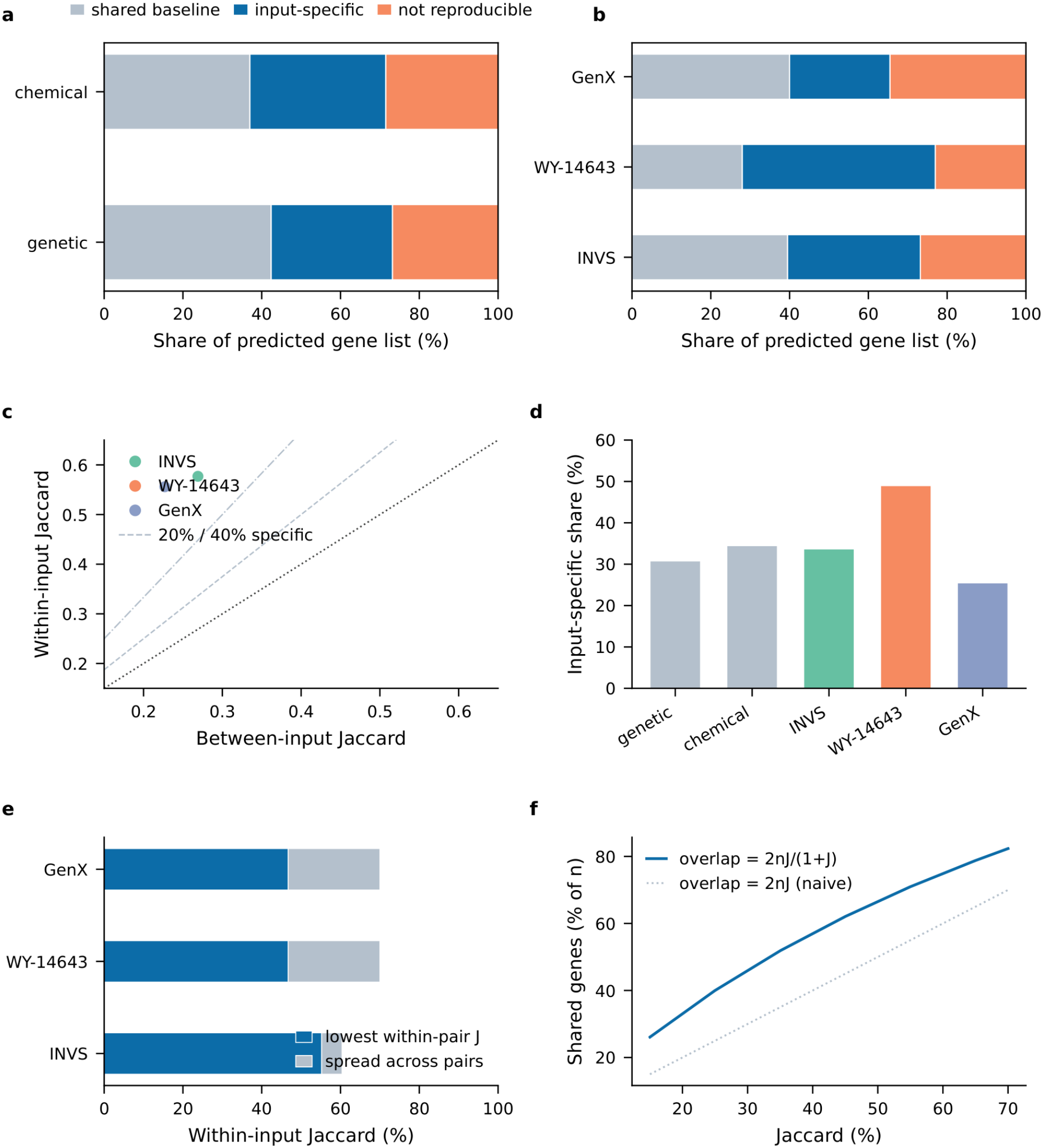
Decomposition of the predicted gene list into a component shared across inputs, a component specific to the input, and a non-reproducible component. (a) Pooled for the genetic and chemical arms. (b) Computed separately for the three inputs that had technical replicates. (c) Within-input against between-input Jaccard for those three inputs; the dotted diagonal is equality and the dashed guides mark 20% and 40% input-specific content. (d) Input-specific share for the two arms and the three replicated inputs. (e) The range of within-input Jaccard across replicate pairs, which shows that a single mean conceals a wide spread. (f) The conversion used throughout: shared genes as a function of Jaccard, comparing the exact relation with the naive 2nJ approximation.

### 3.5 Neither precision nor generation length explains the echo

The 4-bit configuration is a compromise forced by an 11 GB device, so we repeated INVS and ALB in full bfloat16 on the CPU. The first replication used half the decode budget and a different seed, which confounded precision with sampling; we therefore re-ran both inputs at the same budget (1,024 tokens) and the same seed as their 4-bit counterparts. With those matched the two precisions agree closely: on the q < 0.05 definition INVS scored 0.571 against 0.568 and ALB 0.684 against 0.736; on the all-gene definition 0.558 against 0.560 and 0.575 against 0.632. The largest disagreement between precisions is 0.057, whereas changing the truth definition moves the same predictions by up to 0.21. Precision is therefore a minor source of variation here, an order of magnitude smaller than the choice of threshold, and it is not the origin of the behaviour (Fig. 5a). Scored on the two definitions that have enough evaluable genes, the matched-budget bfloat16 reruns differ from their 4-bit counterparts by at most 0.057 (Fig. 5d). The two arms also differ in how they allocate up- and down-regulated genes (Fig. 5e), and the low AUC values are not explained by small evaluation sets (Fig. 5f).

**Fig. 5.**
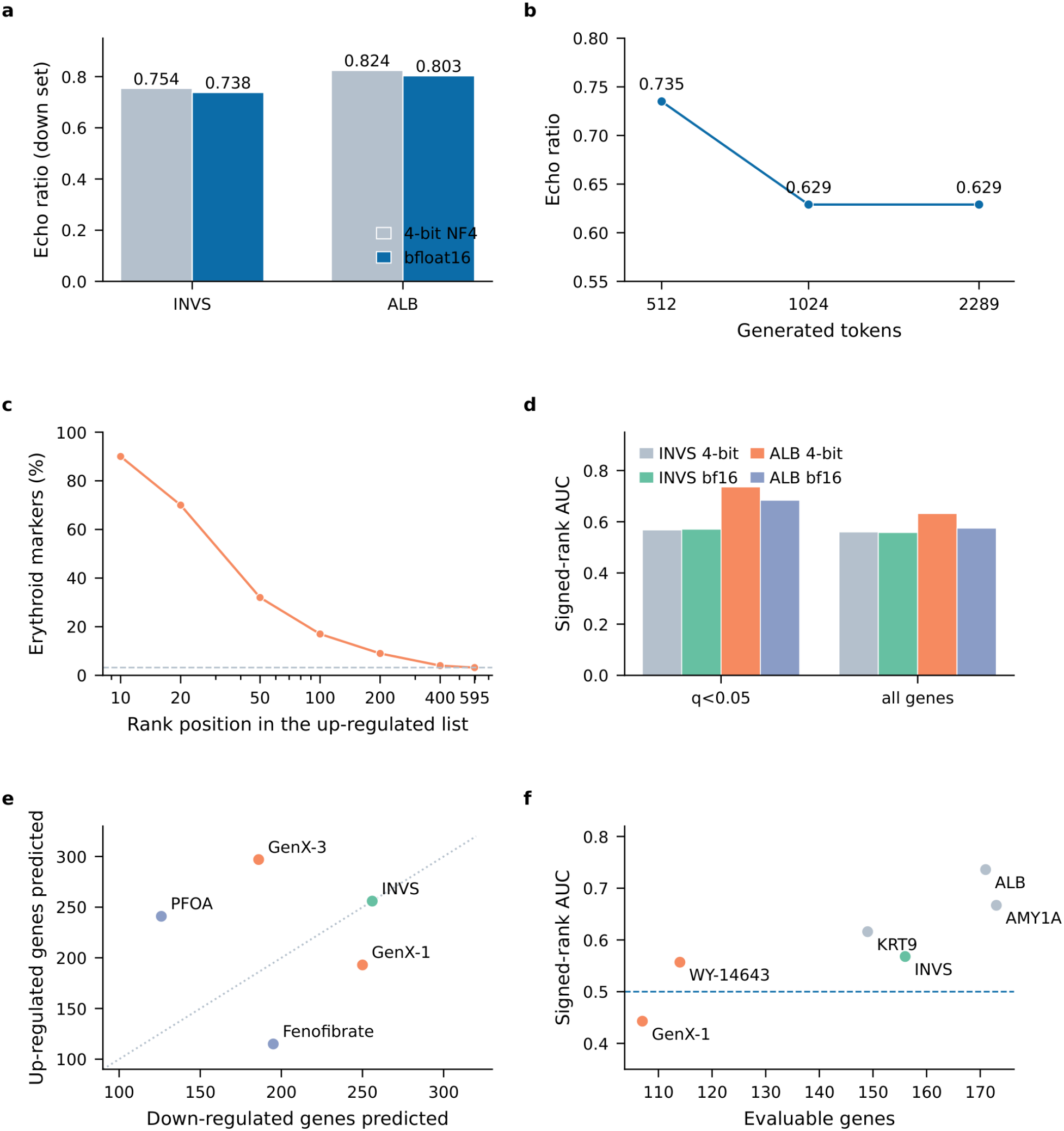
Artefact controls. (a) Echo ratio in 4-bit quantised inference and in full bfloat16 without quantisation. (b) Echo ratio as a function of generation length; the down-regulated set is fixed by 1,024 tokens. (c) Share of erythroid markers against rank position in the up-regulated list. (d) Signed-rank AUC for the matched-budget bfloat16 reruns against their 4-bit counterparts. (e) Up- against down-regulated genes predicted by each run; the genetic arm stays balanced while the chemical arm departs from the diagonal. (f) AUC against the number of evaluable genes, showing that the low scores are not a consequence of small evaluation sets.

Generation length does not explain it either. With max_new_tokens = 8192 the model terminated itself at 2,289 tokens, a behaviour we did not force. The down-regulated set became fixed by 1,024 tokens (the Jaccard index between the first 1,024 tokens and the complete output was 1.000 for the down set), after which the model continued to emit only up-regulated genes, growing that list from 489 to 653 entries. The echo consequently fell from 0.735 over the first 512 tokens to 0.629 over the full output and then remained constant, still 11.4 times the chance level (Fig. 5b and Fig. 5c). The echo is therefore a property of the model’s behaviour and not of where the generation was truncated.

### 3.6 The chemical arm fails the same specificity test

Scoring each compound’s prediction against the in vivo GenX signature gave AUCs between 0.371 and 0.557 across 76–156 evaluable genes. The three GenX replicates averaged **0.411**, whereas four mismatched compounds averaged **0.464**, giving ΔAUC = −0.054 in the same direction as the genetic arm. The single highest score, 0.557, belonged to WY-14643, a compound with no mechanistic relationship to the ground truth and no role in the exposure experiment. All three matched replicates, by contrast, lay below 0.5 (Fig. 1d; Table 2). The chemical arm therefore reproduced the genetic arm’s pattern under an entirely independent control design: the matched input was not better than the mismatched ones, and was in fact slightly worse.

The chemical arm nevertheless differed in two respects that are worth recording. Its input echo was much lower (0.220 to 0.387 across compounds, against 0.680 to 0.824 in the genetic arm), and its up/down lists were asymmetric, ranging from 115/195 to 297/186, rather than the strict 256/256 alternation seen in every genetic run. The two arms therefore fail by different routes, which argues against a single trivial mechanism acting identically in both.

Similarity between compounds did not track chemistry either. Across ten compound pairs, output Jaccard correlated only weakly and non-significantly with ECFP4 Tanimoto similarity (Spearman ρ = 0.358, p = 0.31), and the two PPARα agonists in the panel were the least similar pair (Jaccard 0.141) despite sharing a target. The compound-level similarity structure therefore cannot be interpreted pharmacologically on the present evidence, and we do not do so. PFOS could not be evaluated as a truth set because only 14 genes reached FDR < 0.05, a statistical-power limitation of the exposure experiment rather than of the model.

## 4. Discussion

### 4.1 Principal findings

Two things are true of this audit and they pull in different directions. First, the model responds to its input: three independent runs of the same perturbation agree far more with each other than with any other input, and the same holds in a second cell context with a different decoder. Second, its ranked output carries almost no information about the direction of the real transcriptional response, and the little it carries cannot be separated from what an irrelevant input produces.

Between those two statements sits the finding we did not set out to make. Scoring one set of predictions against three defensible versions of one ground truth produced three different answers: an apparently strong effect against all signed genes when each control is run once (z = −2.81), which shrinks to z = −1.39 once each control is run three times; a non-significant effect at q < 0.05 (−0.094, z = −1.45); and an uninformative result under the pre-specified two-fold criterion (−0.053, z = −0.38, 13–27 evaluable genes). The model, the predictions and the truth table were identical in all three; only the threshold moved. A literature that reports one of these numbers and not the other two is reporting a property of its thresholding convention as though it were a property of the model.

The mechanistic account survives, but only in the arm where it was measured. In the genetic arm most of the predicted down-regulated programme restates the input cell’s own expression profile: 68–87% of those genes were already in the prompt, against a chance level of 5.5%. That is what produces above-chance scores for inputs that cannot be relevant, and it is why the negative controls in this arm behave as they do. In the chemical arm the echo is far weaker (0.220–0.387) and the two arms fail by different routes, so we do not extend the mechanism to that arm.

### 4.2 Why an input echo is the expected failure mode

CellGemma is trained to predict the residual of a transcriptional response relative to a dataset mean-shift baseline. The design is sensible: much of any response is shared across perturbations, and modelling only the residual concentrates capacity on what differs. But it also creates a specific failure mode. If the learned mapping is dominated by expression level rather than by perturbation identity, the output still looks plausible, because highly expressed genes are enriched among true differentially expressed genes [22,23]; echoing them back yields above-chance correlation with nearly any ground truth. The property that makes the failure invisible to a single metric is exactly the property that makes it visible once a negative control is present. Our decomposition quantifies how little of the output is perturbation-specific (30.8% in the genetic arm) and how much is either generic (42.4%) or irreproducible (26.8%).

### 4.3 Implications for the published literature

A substantial body of recent work uses virtual knockout or virtual compound screening as a validation step [24–26], reporting a single area under the curve or correlation and inferring mechanism from the resulting gene list [4–7], a practice that has proved fragile elsewhere in computational biology [27,28]. Our results indicate that such a statistic cannot, on its own, distinguish a working model from one that reports the input back to the user. The remedy is inexpensive and entirely local: three unrelated perturbations processed through the same pipeline, three technical replicates, and one ratio quantifying how much of the prediction was already present in the prompt. Each costs minutes on a single GPU and requires no additional data. Given that the alternative is a literature in which the denominator of every reported metric is unknown, we would argue that these controls should be treated as a precondition for publication rather than as an optional refinement.

### 4.4 A minimum reporting checklist

We propose six items (Table 5) that we believe should accompany any claim of predictive performance for a perturbation model. The first three concern the denominator: at least three negative controls of the same perturbation type processed identically, at least three technical replicates per input with within-input agreement reported, and a primary metric expressed relative to those controls rather than in absolute terms. The remaining three concern interpretation: an explicit input-dependence diagnostic, a decomposition of the output into shared, specific and non-reproducible components, and a statement of numerical precision together with at least one no-quantisation replication of the key result. The list follows the logic of existing reporting standards for high-throughput data [29–31]. It is deliberately minimal. Each item addresses a failure mode that we encountered directly in this study, and each is cheap enough that cost cannot be offered as a reason for omitting it.

**Table 5.** Minimum reporting checklist for perturbation-model performance claims.

| **#** | **Item** | **Rationale** |
|---|---|---|
| 1 | ≥3 negative controls of the same perturbation type, processed identically | establishes the denominator for any metric |
| 2 | ≥3 technical replicates per input, with within-input agreement reported | separates input-specific signal from sampling noise |
| 3 | Primary metric expressed relative to controls (e.g. ΔAUC) | absolute thresholds can be occupied by irrelevant inputs |
| 4 | Input-dependence diagnostic (e.g. echo ratio against the prompt) | detects restatement of the input |
| 5 | Decomposition into shared, input-specific and non-reproducible components | quantifies how much of the output is perturbation-specific |
| 6 | Statement of numerical precision, with one no-quantisation replication | excludes artefactual origins of the reported behaviour |

### 4.5 Limitations

We audited one model, so the checklist transfers to others but the verdict does not. Both ground truths are murine and the model is human; we matched symbols by identity rather than converting orthologs, and the genetic arm rests on K562 for want of a gonadal decoder. The chemical arm is further limited because WY-14643 is absent from both LINCS L1000 phases, so its score is reported without pharmacological interpretation.

## 5. Conclusions

The verdict on a cell-perturbation foundation model in this setting is decided as much by how the ground truth is defined as by anything the model does. The same nineteen inferences, scored against three defensible definitions of one knockout signature, gave a significant directional effect, a non-significant one, and an uninformative one, and the run that appeared worst changed with the definition. Under the pre-specified definition the analysis could not be completed at all: a few dozen genes survived the intersection and every interval spanned 0.5.

We therefore argue for a narrower and more defensible claim than the one we began with. Ranked predictions should be reported with the truth definition, the evaluable gene count and the interval, not with a single area under the curve; negative controls and technical replicates remain necessary but are not sufficient, because a well-behaved control panel can coexist with a conclusion that inverts under a different threshold. The controls are cheap. The threshold is cheaper still, and it is the one most often left out.

## Declarations

### Ethics statement

All animal procedures were approved by the Animal Ethics Committee of the Second Affiliated Hospital and Yuying Children’s Hospital of Wenzhou Medical University (approval number XMSQ-2024-183) and were carried out in accordance with the ARRIVE guidelines. All animals used in this study were male.

### CRediT authorship contribution statement. Yaoyao Dong

Conceptualization, Methodology, Software, Formal analysis, Visualization, Writing – original draft. **Mengyao Yin:** Data curation, Validation. **Mingzheng Li:** Software, Formal analysis. **Zihan Zhao:** Data curation, Validation. **Jiahui Zhou:** Data curation, Validation. **Bin Zheng:** Resources, Investigation. **C. Yan Cheng:** Writing – review & editing, Supervision. **Congying Xie:** Supervision, Resources, Funding acquisition. **Linxi Li:** Conceptualization, Methodology, Software, Formal analysis, Investigation, Supervision, Project administration, Funding acquisition, Writing – original draft, Writing – review & editing. All authors read and approved the final manuscript.

## Data availability

The DESeq2 output for the *Invs* conditional knockout is available from the corresponding author on reasonable request. GSE262137 is publicly available from NCBI GEO [19]. All raw model generations (19 runs), parsed gene lists, analysis scripts and the vector figure panels are deposited at Zenodo under DOI 10.5281/zenodo.24768865 (concept DOI, always resolving to the latest version; version 1.3: 10.5281/zenodo.24829152)

## Declaration of generative AI and AI-assisted technologies in the manuscript preparation process

During the preparation of this work the authors used a large language model-based writing assistant to help structure the manuscript, draft section outlines, and improve readability. The assistant was not used to generate data, perform statistical analyses, or interpret results; all numerical results were produced by the analysis code described in Section 2 and were independently checked by the authors. After using this tool, the authors reviewed and edited the content as needed and take full responsibility for the content of the published article.

## References

1. All entries were verified against PubMed and/or Crossref on 3-5 December 2026. From entry 19 onward each record was required to agree on four independent fields (title, first author, journal, year); records that matched only on title were discarded, because same-title papers in other journals produced four false positives in an earlier automated pass. Entry 6 is the model card, which has no PubMed record.

1. Lotfollahi M, et al. scGen predicts single-cell perturbation responses. Nature Methods. 2019;16(8):715–721. doi:10.1038/s41592-019-0494-8

2. Lotfollahi M, et al. Predicting cellular responses to complex perturbations in high-throughput screens. Molecular Systems Biology. 2023;19(6):e11517. doi:10.15252/msb.202211517

3. Theodoris CV, et al. Transfer learning enables predictions in network biology. Nature. 2023;618(7965):616–624. doi:10.1038/s41586-023-06139-9

4. Cui H, et al. scGPT: toward building a foundation model for single-cell multi-omics using generative AI. Nature Methods. 2024;21(8):1470–1480. doi:10.1038/s41592-024-02201-0

5. Hao M, et al. Large-scale foundation model on single-cell transcriptomics. Nature Methods. 2024;21(8):1481–1491. doi:10.1038/s41592-024-02305-7

6. Google DeepMind. CellGemma model card. 2026. https://gemma.ai/models/cellgemma/model-card/

7. Dixit A, et al. Perturb-Seq: dissecting molecular circuits with scalable single-cell RNA profiling of pooled genetic screens. Cell. 2016;167(7):1853–1866.e17. doi:10.1016/j.cell.2016.11.038

8. Norman TM, et al. Exploring genetic interaction manifolds constructed from rich single-cell phenotypes. Science. 2019;365(6455):786–793. doi:10.1126/science.aax4438

9. Replogle JM, et al. Mapping information-rich genotype-phenotype landscapes with genome-scale Perturb-seq. Cell. 2022;185(14):2559–2575.e28. doi:10.1016/j.cell.2022.05.013

10. Subramanian A, et al. A next generation connectivity map: L1000 platform and the first 1,000,000 profiles. Cell. 2017;171(6):1437–1452.e17. doi:10.1016/j.cell.2017.10.049

11. Ahlmann-Eltze C, et al. Deep-learning-based gene perturbation effect prediction does not yet outperform simple linear baselines. Nature Methods. 2025;22(8):1657–1661. doi:10.1038/s41592-025-02772-6

12. Squair JW, et al. Confronting false discoveries in single-cell differential expression. Nature Communications. 2021;12(1):5692. doi:10.1038/s41467-021-25960-2

13. Murphy AE, Skene NG. A balanced measure shows superior performance of pseudobulk methods in single-cell RNA-sequencing analysis. Nature Communications. 2022;13(1):7851. doi:10.1038/s41467-022-35519-4

14. Luecken MD, et al. Benchmarking atlas-level data integration in single-cell genomics. Nature Methods. 2022;19(1):41–50. doi:10.1038/s41592-021-01336-8

15. Griswold MD. The central role of Sertoli cells in spermatogenesis. Seminars in Cell & Developmental Biology. 1998;9(4):411–416. doi:10.1006/scdb.1998.0203

16. Fenton SE, et al. Per- and polyfluoroalkyl substance toxicity and human health review: current state of knowledge and strategies for informing future research. Environmental Toxicology and Chemistry. 2021;40(3):606–630. doi:10.1002/etc.4890

17. Blake BE, Fenton SE. Early life exposure to per- and polyfluoroalkyl substances (PFAS) and latent health outcomes: a review including the placenta as a target tissue and possible driver of peri- and postnatal effects. Toxicology. 2020;443:152565. doi:10.1016/j.tox.2020.152565

18. Simons M, et al. Inversin, the gene product mutated in nephronophthisis type II, functions as a molecular switch between Wnt signaling pathways. Nature Genetics. 2005;37(5):537–543. doi:10.1038/ng1552

19. Boyd RI, et al. Perfluorooctanesulfonic Acid Alters Pro-Cancer Phenotypes and Metabolic and Transcriptional Signatures in Testicular Germ Cell Tumors. Toxics. 2024;12(4):232. doi:10.3390/toxics12040232

20. Benjamini Y, et al. Controlling the False Discovery Rate: A Practical and Powerful Approach to Multiple Testing. Journal of the Royal Statistical Society Series B: Statistical Methodology. 1995;57(1):289–300. doi:10.1111/j.2517-6161.1995.tb02031.x

21. Roohani Y, et al. Predicting transcriptional outcomes of novel multigene perturbations with GEARS. Nature Biotechnology. 2023;42(6):927–935. doi:10.1038/s41587-023-01905-6

22. Heimberg G, et al. Low Dimensionality in Gene Expression Data Enables the Accurate Extraction of Transcriptional Programs from Shallow Sequencing. Cell Systems. 2016;2(4):239–250. doi:10.1016/j.cels.2016.04.001

23. Svensson V, et al. Exponential scaling of single-cell RNA-seq in the past decade. Nature Protocols. 2018;13(4):599–604. doi:10.1038/nprot.2017.149

24. Ioannidis JPA, et al. Why Most Published Research Findings Are False. PLoS Medicine. 2005;2(8):e124. doi:10.1371/journal.pmed.0020124

25. Begley CG, et al. Raise standards for preclinical cancer research. Nature. 2012;483(7391):531–533. doi:10.1038/483531a

26. Errington TM, et al. Investigating the replicability of preclinical cancer biology. eLife. 2021;10. doi:10.7554/elife.71601

27. Varoquaux G, et al. Machine learning for medical imaging: methodological failures and recommendations for the future. npj Digital Medicine. 2022;5(1). doi:10.1038/s41746-022-00592-y

28. Roberts M, et al. Common pitfalls and recommendations for using machine learning to detect and prognosticate for COVID-19 using chest radiographs and CT scans. Nature Machine Intelligence. 2021;3(3):199–217. doi:10.1038/s42256-021-00307-0

29. Sandve GK, et al. Ten Simple Rules for Reproducible Computational Research. PLoS Computational Biology. 2013;9(10):e1003285. doi:10.1371/journal.pcbi.1003285

30. Peng RD, et al. Reproducible Research in Computational Science. Science. 2011;334(6060):1226–1227. doi:10.1126/science.1213847

31. Brazma A, et al. Minimum information about a microarray experiment (MIAME)—toward standards for microarray data. Nature Genetics. 2001;29(4):365–371. doi:10.1038/ng1201-365

